# AOP-Wiki RDF Dashboard: following the AOP-Wiki across releases with transparent SPARQL queries

**DOI:** 10.64898/2026.12.28.777156

**Authors:** Marvin Martens

**Affiliations:** Department of Translational Genomics, NUTRIM Institute of Nutrition and Translational Research in Metabolism, Maastricht University, 6229 ER Maastricht, the Netherlands

**Keywords:** Adverse Outcome Pathway, RDF, SPARQL, FAIR data, data visualization

## Abstract

The AOP-Wiki is the community repository of Adverse Outcome Pathways (AOPs). It is curated continuously and published as quarterly exports. Each release is a separate XML file, so comparing releases takes extra work. The AOP-Wiki RDF Dashboard is an open web application that extends the AOP-Wiki RDF with a SPARQL endpoint containing the 35 quarterly releases from April 2018 to October 2026 as separate dated named graphs. More than 70 interactive views show the state of the resource, its growth, and what changed between any two releases. Results depend on the release: of the 209 AOPs that had Key Events in April 2018, 74 (35%) have a different set of Key Events in October 2026, and most of the rise in AOP annotation completeness since 2020 comes from fields added to the export. Plots are shown with SPARQL queries that readers can run and adapt. Data and figures can be downloaded, and bundles for the two most recent releases are archived with DOIs.

## 1. Introduction

Adverse Outcome Pathways (AOPs) organise mechanistic toxicology as causal chains: a Molecular Initiating Event (MIE) leads, through measurable Key Events (KEs) and the KE Relationships (KERs) between them, to an Adverse Outcome (AO) of regulatory concern [1]. The community curates this knowledge in the AOP-Wiki, which the Society for the Advancement of Adverse Outcome Pathways (SAAOP) maintains under the guidance of the OECD Advisory Group on Emerging Science in Chemicals Assessment (ESCA). Computational tools now build on it, for example for AOP network reconstruction [2] and text-mining-assisted AOP development [3], and the AOP-Wiki links to several of them, including AOP-helpFinder and the AOP-Wiki RDF described below, as third-party tools. Since 2022, snapshots of the AOP-Wiki were converted to the Resource Description Framework (RDF) and served through an endpoint for its query language, SPARQL, so that AOP content could be queried and federated with data on genes, chemicals and ontologies [4].

That resource, like the AOP-Wiki download it mirrors, shows one snapshot of the data. The AOP-Wiki itself keeps changing: between releases, new AOPs are added and existing KEs are replaced or re-annotated. Jaylet et al. mapped the biological and disease gaps in the AOP-Wiki [5], but whether such gaps are closing is hard to check. The AOP-Wiki publishes its quarterly exports as XML files and keeps an edit history for AOP, KE and KER pages, but neither can be queried across releases. Answering a question as ordinary as *has annotation completeness improved since 2020?* has meant downloading and parsing many quarterly XML exports by hand.

Published figures have a related problem. Without the code or the query that produced it, a bar chart of “AOPs per organ” can be neither checked nor redrawn for a newer release.

The software described here combines parts that exist separately: the published exports, their conversion to RDF, and plots that lead back to their queries, as in Scholia’s profiles built on Wikidata [6]. All releases are in one endpoint, so comparing completeness, the sharing of KEs or the make-up of a single AOP between two dates no longer starts with assembling snapshots. Each plot shows the query it is based on.

## 2. Methods and implementation

### 2.1. Software architecture

The software consists of two components: a versioned RDF backend and a dashboard built on top of it.

Every quarterly AOP-Wiki XML release from April 2018 to October 2026 is converted to RDF/Turtle with the open converter behind the AOP-Wiki RDF [4], and loaded into an OpenLink Virtuoso triple store as its own named graph, http://aopwiki.org/graph/YYYY-MM-DD. Since 2022 the converter has moved from a Jupyter notebook to a Python script, filters gene mentions more strictly, and handles the older XML structure of the early releases. A query scoped to a single `GRAPH` returns the state of the AOP-Wiki at that date; a query that ranges over the dated graphs returns a time series. Keeping each release as a full, independent copy is an established strategy for archiving RDF [7]. This takes more storage than keeping only the differences between releases, but old and current releases can then be queried in the same way. Gene and chemical annotations are mapped to other databases through BridgeDb [8] and written as identifiers.org IRIs [9].

To validate the conversion, the content listed in Table 1 was compared between the source XML and the graphs, value by value, for all 35 releases. The values were identical except for 73 text values that lost a backslash and 326 process terms of biological events (9 or 10 per release), from the Molecular Interactions ontology, that have a malformed IRI. An empty XML field gives no triple, HTML tags are removed from text, and a term from a source the converter does not recognise, such as the AOP-Wiki’s own taxon codes, is kept as text. Some fields are not converted, among them reference lists and KE dates. Gene associations and BridgeDb cross-references are added during conversion, have no counterpart in the XML and are not covered by this check.

**Table 1:** Values in the source XML and how many of them differ in the named graphs, summed over the 35 releases. KE links include MIEs and AOs. Other annotations are cell, organ, taxon, sex, life stage, level of organisation, status, stressors and their chemicals.

| Content compared | In XML | Different |
|---|---|---|
| AOPs, KEs, KERs and stressors | 136,870 | 0 |
| AOP to KE links | 87,654 | 0 |
| AOP to KER links | 78,165 | 0 |
| Upstream and downstream KEs of KERs | 116,610 | 0 |
| Titles | 78,565 | 0 |
| Descriptive text, without HTML tags | 149,298 | 73 |
| Biological events (process, object, action) | 33,114 | 326 |
| Other annotations | 258,150 | 0 |

The date in a graph name is the release date of the AOP-Wiki export, not the date of conversion. All 35 graphs were made with one version of the converter (tag v2.2 of https://github.com/marvinm2/AOPWikiRDF, a separate repository from the dashboard) between June and October 2026. Each graph states its source file, its conversion date, the import dates of the gene and protein mapping files, and triple counts; the converter version and the BridgeDb release are not yet recorded in it. A graph can be regenerated under the same name, for instance with a newer converter, and the endpoint does not keep the earlier content.

The dashboard is a Flask application that queries this endpoint over SPARQL 1.1 and renders results with Plotly and D3.js; the KE network view is drawn with Cytoscape.js [10]. Both components are deployed as containers, and the application can be pointed at another endpoint with the same graphs (Fig. 1).

**Figure 1:**
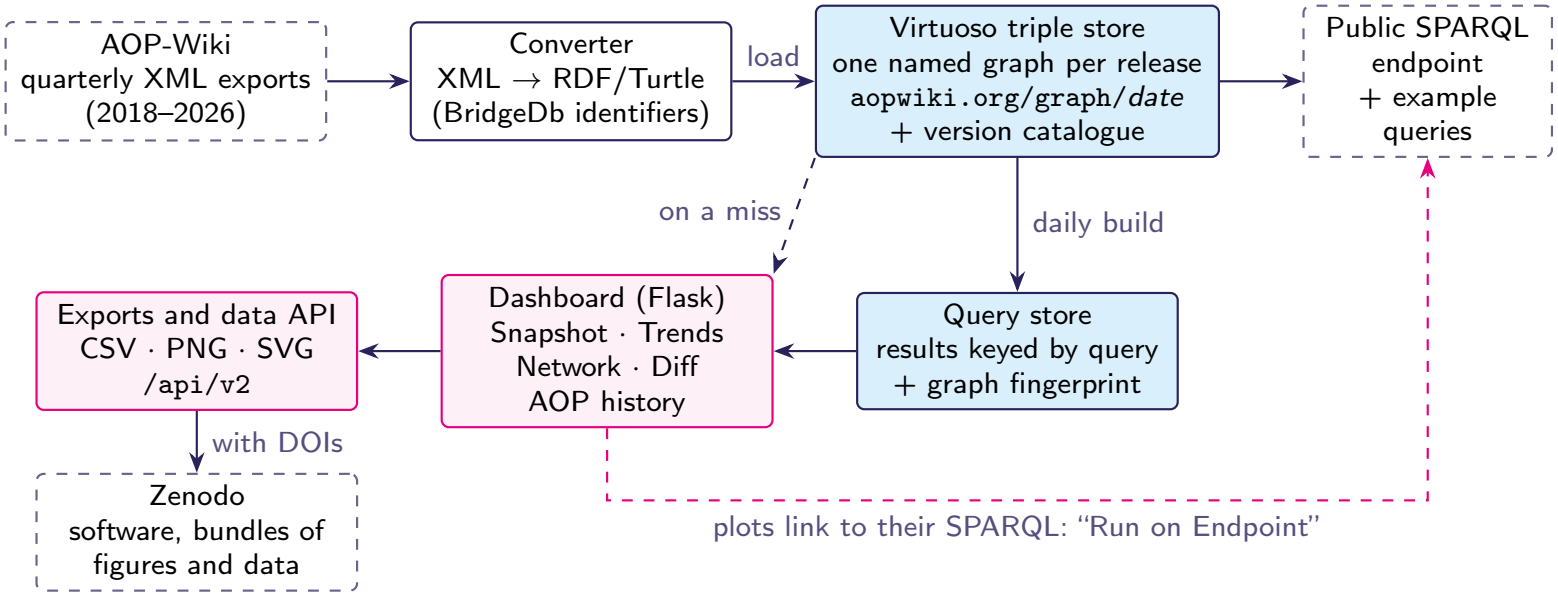
Architecture. Each quarterly AOP-Wiki export is converted to RDF and loaded as its own dated named graph. A daily build stores the results of the queries behind the views, and the dashboard reads from that store. Plots link to the public endpoint with their queries. Software releases, and bundles of figures and data for the two most recent releases, are archived on Zenodo.

The two components share only the named graphs. A new quarter becomes visible after one more graph is loaded and the build described below has run; the application itself does not change.

A loaded release does not change between conversions, and neither do the results of queries against it. Each result is kept in a persistent query store, keyed by the query text and a fingerprint of the graphs used by the query: their triple counts and conversion dates, not a hash of their content. A daily build recomputes, for every release, only the views whose results are missing or out of date. After a graph is reloaded, the views show the earlier results until the next build. Results are served from the query store, with the live endpoint as fallback on a miss, so a page view normally triggers no query to the endpoint; the history of a single AOP is the exception and is queried on demand. The same results are served as JSON through a versioned data API (`/api/v2`). Other software can use it to retrieve the numbers behind any plot without scraping the pages; the network explorer has its own JSON routes.

The 35 graphs contain 5.9 million triples in a 220 MB database, and the query store contains about 4,500 results in 50 MB of compressed files. Converting and validating the October 2026 release took 8 minutes on a GitHub Actions runner. Filling the query store took 6 to 11 minutes after a change to the application, and at most two minutes with nothing new to compute. Entity counts, for one release or for all 35, take 0.6 s or less even with live queries. The store mainly speeds up heavy views; comparing two releases took 5 to 6 s with live queries and 0.3 s from the store (medians of five sequential requests on 21 and 22 December 2026, from an external client; Virtuoso 7.20 with a 4 GB memory limit on a shared server with an Intel Xeon E3-1230 v6 processor, data already in memory).

### 2.2. Software functionalities

The application provides more than 70 interactive views (Fig. 2):

**Figure 2:**
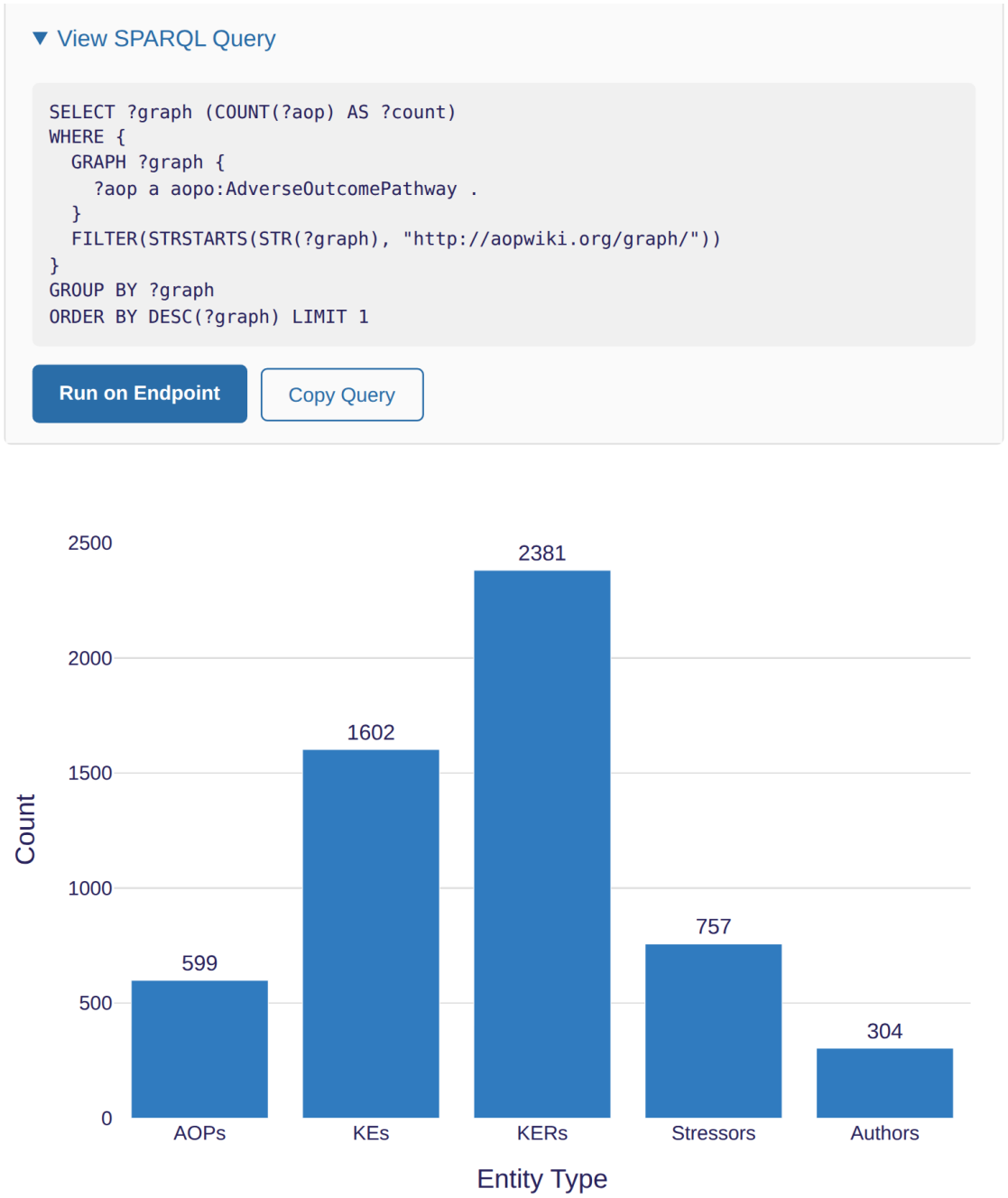
Entity counts in the October 2026 release, with the SPARQL query shown for the plot (cropped screenshot). The panel shows the query for the AOP count. The bars for KEs, KERs and stressors use the same query with a different class, and the last bar counts distinct creators. This query takes the newest release at the time it is run; naming a dated graph instead fixes the release. Buttons run the query on the live endpoint, or copy it. The first four counts match the last point in Fig. 3.

- **Snapshot views**. Entity counts, annotation completeness by OECD status, ontology usage and term reuse, KE reuse across pathways, taxonomic and life-stage coverage, organ-system coverage, and path lengths from MIE to AO. A version scrubber redraws any of them for an earlier release. The network explorer shows the KE network of the latest release.
- **Trend views**. The same and further properties across the 35 dated graphs, as absolute counts and as deltas or percentages. Trends over the releases can be limited to a date range, which is then also applied to their queries.
- **Version comparison**. A diff explorer lists the AOPs, KEs, KERs and stressors added, removed or edited between any two releases, and the OECD status changes between them. An AOP history page shows when each KE joined or left a given AOP. A network evolution view draws the KE network of every release on one shared layout, in which each KE keeps its position across releases.
- **Query transparency**. Every plot except the network explorer has a methodology panel with the SPARQL behind it and buttons to run a query on the live endpoint or copy it. The queries are curated and version-controlled, and continuous integration checks that they still run and return data. Most snapshot queries specify the dated graph of the selected release. A query is not always the whole computation. About a quarter of the plots draw query results as they are; the others add arithmetic, such as percentages or quarterly differences, or process the results further, for example to bin counts, score completeness, compare releases or map terms to organ systems. The processing is described in the panel; where series differ only in the class counted, it may show the query for one of them.
- **Export**. The data behind any plot download as CSV, and the figure as PNG or SVG (the network explorer exports its graph as JSON and its metrics as CSV). A CSV names the endpoint and, for a snapshot, the dated graph; the data API also returns the queries.

## 3. Results

Across the 35 releases, the AOP-Wiki grew from 219 to 599 AOPs, from 911 to 1602 KEs, from 1056 to 2381 KERs, and from 306 to 757 stressors (Fig. 3). The exports leave out KEs and KERs that belong to no AOP, so the counts of these two are lower than the totals on the AOP-Wiki’s own metrics page.

**Figure 3:**
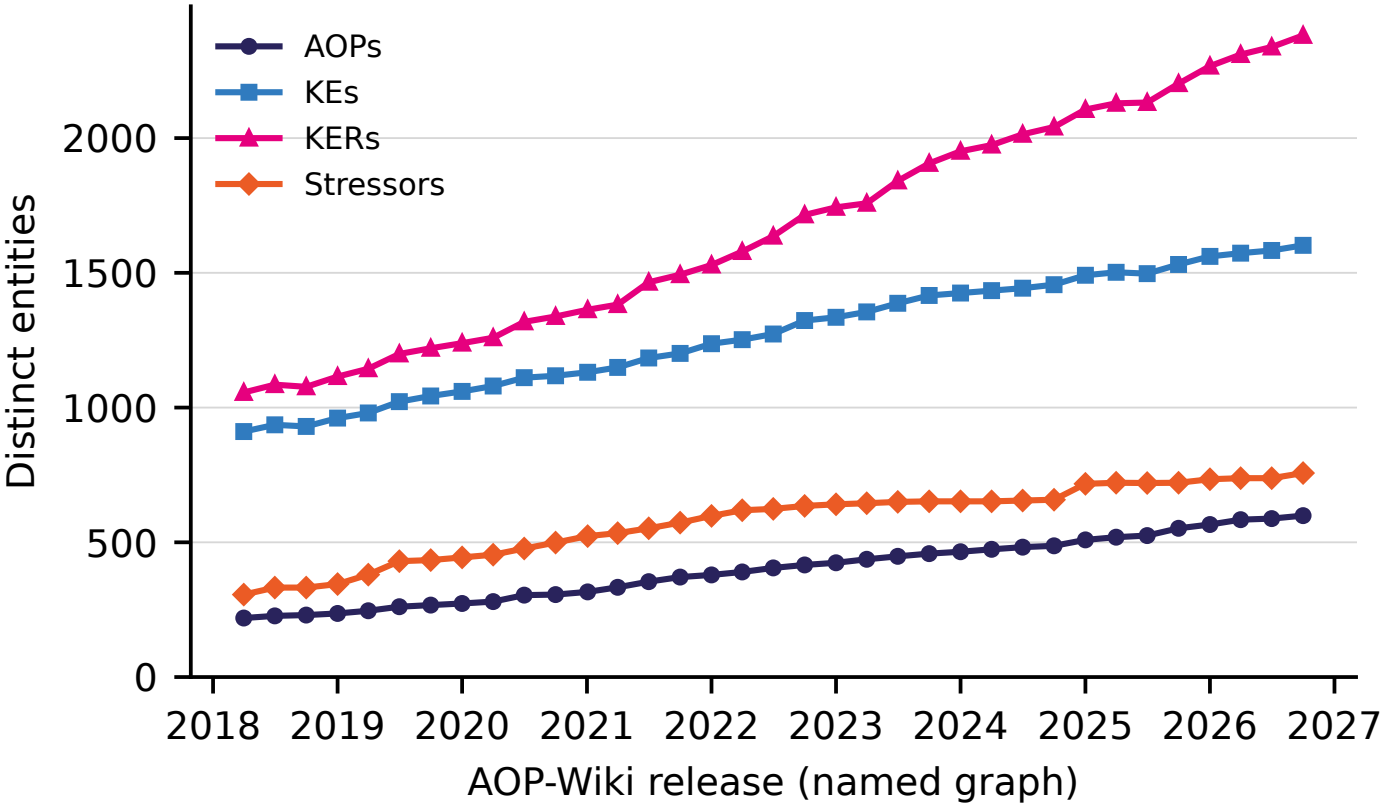
Number of AOPs, KEs, KERs and stressors in each of the 35 quarterly AOP-Wiki releases (April 2018 to October 2026), counted in the dated named graphs of the versioned endpoint.

Whether annotation completeness has improved since 2020, the question from the introduction, takes more care. I measure completeness as the share of optional properties present on an entity, averaged over all entities of a type in a release. A property is optional if `property_labels.csv` in the dashboard repository lists it for that type and no release has it on every entity. Each property counts once, whatever its content; the measure says nothing about quality.

Between January 2020 and October 2026 the mean for AOPs rose from 46.2% to 55.9%, but 7.7 of these 9.7 points come from taxonomic applicability and licence, which the 2020 export did not contain for AOPs. Without these two and the status property, whose source fields also changed, it rose from 50.1% to 55.6% (Table 2). KEs look stable overall, but four of their eleven properties belong to one annotation, the biological event (the link to it and its process, object and action), which most newer KEs lack. With these four counted as one, the mean rose from 28.9% to 34.0%. For the entities present in both releases the mean rose for all four types. The decline for stressors comes entirely from new entries. The queries in the panel of this view use a shortened example of the property list.

**Table 2:**
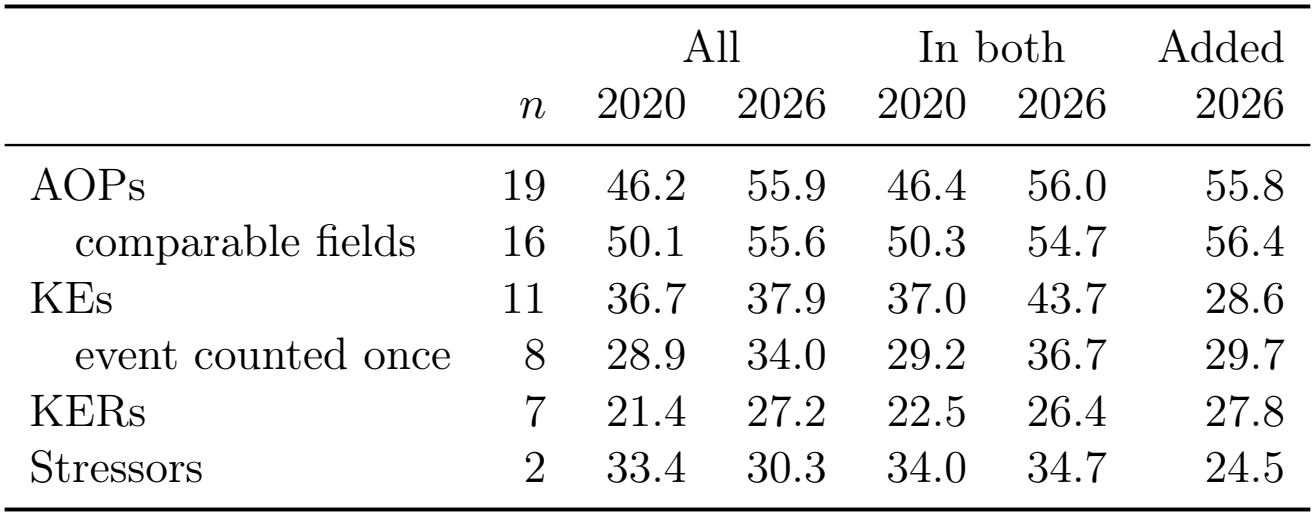
Mean annotation completeness (%) in the January 2020 and October 2026 releases over *n* optional properties, for all entities, for those present in both releases (272 AOPs, 980 KEs, 1058 KERs, 432 stressors) and for those added since (327, 622, 1323 and 325). Comparable fields leave out taxonomic applicability, licence and status, whose source fields changed in the AOP-Wiki export during this period. Event counted once: the four properties of the biological event count as one.

The sharing of KEs between AOPs has increased. In April 2018, 250 of 911 KEs (27%) were part of more than one AOP, in any role from MIE to AO; in October 2026 this was 604 of 1602 (38%). “Increase, Oxidative Stress” (KE 1392) went from 2 AOPs to 72, and 25 of these had earlier used one of four other oxidative stress KEs that are no longer in the AOP-Wiki. The share of all AOPs linked to at least one other AOP through a shared KE rose from 82% (180 of 219) to 88% (528 of 599); among AOPs that list KEs it rose from 86% to 97%.

Growth curves do not show what changed between releases. In the diff explorer for the two most recent releases, July and October 2026, the net gain of 43 KERs is 52 added and 9 removed. Eleven AOPs are new. Of the existing AOPs, 25 were edited, 5 changed only in their links and 3 only in metadata (classes explained below); 6 of the 25 moved from no OECD status to “Under Development”.

An entity is added or removed when its identifier occurs in only one of the two graphs. For an entity in both, all triples about it are compared through a hash per triple, and the class follows from the predicates that differ: metadata only (creation or modification date, licence, access rights), links only (KEs, KERs, stressors or the AOPs it is part of, with or without metadata), or edited (anything else, such as a title, description or ontology term). The queries that fetch the hashes are shown with the plot; the classification is done in Python.

Between these two releases, “Reduced, BDNF (Brain-derived neurotrophic factor)” (KE 1335) disappeared, and the four AOPs that used it now contain “Reduced levels of BDNF” (KE 381). The explorer lists KE 1335 and five KERs as removed, five KERs as added, and the four AOPs and KE 381 as changed only in their links.

A difference between two graphs need not be a change in the AOP-Wiki. Both graphs were made with the same converter version, and all 78 AOPs, KEs and KERs listed as edited also differ in the source XML. “Added” and “removed” refer to the export, which contains only KEs and KERs that belong to an AOP: three of the nine removed KERs still have a page in the AOP-Wiki. Changes in the export format also show up: AOP taxa are exported only from July 2022, and 205 AOPs count as edited in that release for that reason alone.

The history page of a single AOP sets every KE it has ever had against the releases in which it appeared (Fig. 4). This allows an older study to be compared with the release it used. All 209 AOPs that had KEs in April 2018 are still in the October 2026 release, but a count on the endpoint shows that 74 of them (35%) now have a different set of KEs. In 65 of these, KEs were both added and removed, mostly by replacement: in 49 the number of KEs is unchanged. Some replacements only swap a near-duplicate for a shared KE, as when “Increased, Oxidative Stress” (KE 1088) gave way to KE 1392 in five AOPs. A different set of KEs does not always mean a different mechanism.

**Figure 4:**
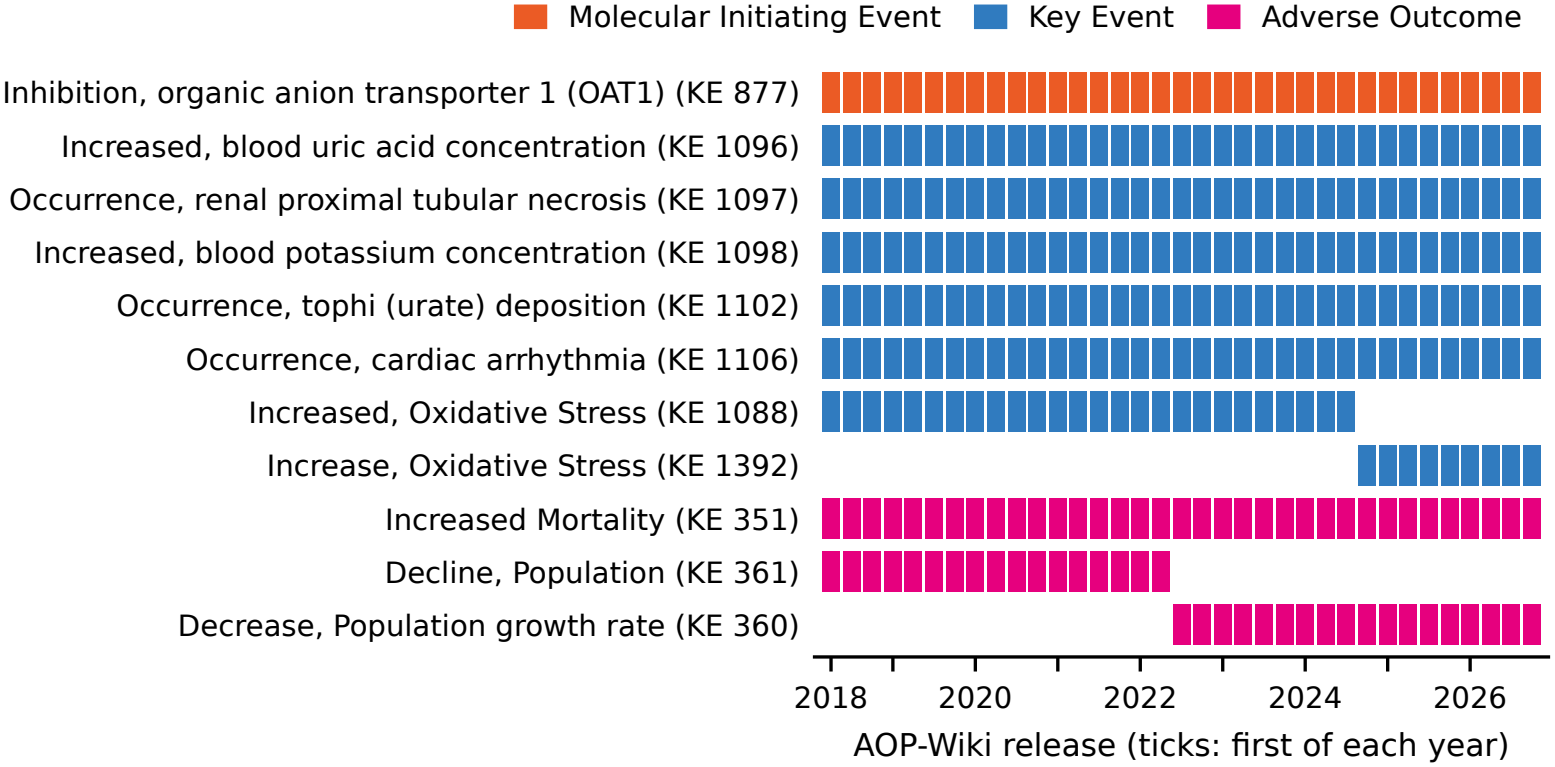
KEs of AOP 138 in the 35 releases, as on its history page. A square marks a release in which the AOP contains the KE, coloured by its role. In July 2022 “Decline, Population” (KE 361) was replaced by “Decrease, Population growth rate” (KE 360), and in October 2024 “Increased, Oxidative Stress” (KE 1088) by “Increase, Oxidative Stress” (KE 1392). Titles are the most recent ones.

The data of a figure can also be checked without the application. For the October 2026 release, the panel of the KE reuse distribution gives a query on the graph http://aopwiki.org/graph/2026-10-01 that returns one row per KE with its number of AOPs: 1602 rows, of which 604 have more than one AOP. Binned as in the figure (1, 2, 3, 4, 5, 6 to 10, 11 or more), they equal the archived data (10.5281/zenodo.25296022). Changing the date in the query gives the same table for another release.

## 4. Discussion

About a third of the AOPs from April 2018 now have a different set of KEs. Studies based on an older release should state which release they used.

Completeness rose for AOPs, but most of the raw rise came from fields added to the export. Trends in completeness need a check of which fields each release contains. Such checks can be done with SPARQL on the versioned endpoint, without parsing XML files. Pollesch et al. followed the growth of the AOP network in another way, by building it up from the 187 AOPs of that time, one at a time [11].

Each figure in the dashboard is provided with its queries, the release it shows and the underlying data. The queries alone do not reproduce every figure, for the reasons given in Section 2. For the July and October 2026 releases, bundles on Zenodo fix the figures and their data under a version DOI, and the archived software release contains the processing code. A figure from one of these releases can be cited together with the data it was drawn from. This applies the FAIR principles [12] to figures, in line with the community roadmap for FAIR AOPs [13].

The RDF of the current AOP-Wiki is also available on Zenodo. On 21 December 2026 that record showed 11,893 unique downloads, summed over the 25 versions released since August 2024. Zenodo counts scripts as well as people, and the number says nothing about use of the dashboard.

Usage totals of the dashboard are public at `/stats` and `/api/usage`. They include automated requests, because the counter stores no addresses, user agents or sessions.

The endpoint and the dashboard are deployed and maintained as part of the Virtual Human Platform for Safety Assessment (VHP4Safety), and the snapshot history is refreshed quarterly: a scripted pipeline converts each new release and stops if a Turtle file does not parse or an entity type is empty. After loading, a second script checks that no entity count has fallen below 90% of the previous quarter. The data are not edited by hand. Six example queries for cross-version questions are stored in the endpoint as the named graph https://aopwiki-multirdf.vhp4safety.nl/.well-known/sparql-examples and in the `examples/` directory of the pipeline repository, in the SHACL-based format that SPARQL editors and query-assistance tools read. If the public endpoint is unavailable, it can be rebuilt from the AOP-Wiki XML releases with the data pipeline on GitHub, which includes the converter as a submodule.

Other knowledge bases with regular releases could be served in the same way, because one named graph per release and curated queries beside the figures use only standard technology. I have not tested this, and the converter, the queries and the property list would have to be rewritten.

## 5. Conclusions

In the AOP-Wiki RDF Dashboard, the quarterly releases of a continuously curated toxicology knowledge base since April 2018 are kept in one queryable endpoint, and plots are shown together with the SPARQL queries behind them. It is based on the AOP-Wiki and its conversion to RDF [4], and replaces neither. The dashboard can only reflect what the AOP-Wiki records and what the converter captures. The fields in the export have also changed over time, and a trend can reflect these changes as well as the curation. Only the quarterly states are included: an edit made and undone within a quarter does not appear, and the AOP-Wiki’s own page histories remain the record of individual edits. All releases were converted in 2026 with the mappings available that year, so gene annotations in old graphs, or in a rebuilt endpoint, are not those a user would have seen when the release came out. Both components are open source and archived with DOIs; the converter is on GitHub.

## Data availability

The versioned SPARQL endpoint is at https://aopwiki-multirdf.vhp4safety.nl/sparql and the dashboard at https://aopwiki-dashboard.vhp4safety.nl. The validation, the comparisons in Table 2, the counts of shared and replaced KEs and the timings were computed with separate scripts, which are in the `paper/` directory of the data-pipeline repository. Source code is available under the MIT licence at https://github.com/marvinm2/AOP-Wiki-RDF-dashboard (dashboard, archived at concept DOI 10.5281/zenodo.21384259; v2.2 is 10.5281/zenodo.25302596) and https://github.com/marvinm2/AOP-Wiki_multi-endpoint (data pipeline, concept DOI 10.5281/zenodo.21384261; v1.1 is 10.5281/zenodo.25209421). The current AOP-Wiki RDF, a separate conversion, is archived at concept DOI 10.5281/zenodo.13353286; the per-release RDF served by the endpoint is not archived with a DOI; it can be regenerated with the data pipeline and declares CC-BY-SA 4.0 in its metadata. Plot-and-data bundles exist for the July and October 2026 releases and for the trend views, at concept DOI 10.5281/zenodo.20496414 (October 2026 and trends: 10.5281/zenodo.25296022; July 2026: 10.5281/zenodo.21619183). The dashboard is also distributed as a container image, ghcr.io/marvinm2/aopwiki-dashboard (release v2.2 is tag `sha-0aaa280`), and the data-pipeline repository provides a `docker compose` configuration for a local Virtuoso backend.

## Use of AI tools

During the preparation of this work, the author used Claude (Anthropic) to revise the text, run and check the analyses, prepare the figures, and help develop the software described here. The author reviewed and edited the content as needed and takes full responsibility for the content of the published article.

## References

[1] G. T. Ankley, R. S. Bennett, R. J. Erickson, D. J. Hoff, M. W. Hornung, R. D. Johnson, D. R. Mount, J. W. Nichols, C. L. Russom, P. K. Schmieder, J. A. Serrano, J. E. Tietge, D. L. Villeneuve, Adverse outcome pathways: a conceptual framework to support ecotoxicology research and risk assessment, Environmental Toxicology and Chemistry 29 (3) (2010) 730–741. doi:10.1002/etc.34.

[2] N. Yarar, M. Martens, T. Rognes, J. Lavender, H. Dirven, K. Audouze, M. W. Wojewodzic, AOP-networkFinder—a versatile tool for the reconstruction and visualization of Adverse Outcome Pathway networks from AOP-Wiki, Bioinformatics Advances 5 (1) (2025) vbaf007. doi:10.1093/bioadv/vbaf007.

[3] T. Jaylet, F. Jornod, Q. Capdet, O. Armant, K. Audouze, AOP-helpFinder 3.0: from text mining to network visualization of key event relationships, and knowledge integration from multiple sources, Bioinformatics 41 (7) (2025) btaf381. doi:10.1093/bioinformatics/btaf381.

[4] M. Martens, C. T. Evelo, E. L. Willighagen, Providing adverse outcome pathways from the AOP-Wiki in a semantic web format to increase usability and accessibility of the content, Applied In Vitro Toxicology 8 (1) (2022) 2–13. doi:10.1089/aivt.2021.0010.

[5] T. Jaylet, T. Coustillet, N. M. Smith, et al., Comprehensive mapping of the AOP-Wiki database: identifying biological and disease gaps, Frontiers in Toxicology 6 (2024) 1285768. doi:10.3389/ftox.2024.1285768.

[6] F. Å. Nielsen, D. Mietchen, E. Willighagen, Scholia, scientometrics and Wikidata, in: The Semantic Web: ESWC 2017 Satellite Events, Vol. 10577 of Lecture Notes in Computer Science, Springer International Publishing, 2017, pp. 237–259. doi:10.1007/978-3-319-70407-4_36.

[7] J. D. Fernández, J. Umbrich, A. Polleres, M. Knuth, Evaluating query and storage strategies for RDF archives, Semantic Web 10 (2) (2019) 247–291. doi:10.3233/SW-180309.

[8] M. P. van Iersel, A. R. Pico, T. Kelder, J. Gao, I. Ho, K. Hanspers, B. R. Conklin, C. T. Evelo, The BridgeDb framework: standardized access to gene, protein and metabolite identifier mapping services, BMC Bioinformatics 11 (2010) 5. doi:10.1186/1471-2105-11-5.

[9] S. M. Wimalaratne, N. Juty, J. Kunze, G. Janée, J. A. McMurry, N. Beard, R. Jimenez, J. S. Grethe, H. Hermjakob, M. E. Martone, T. Clark, Uniform resolution of compact identifiers for biomedical data, Scientific Data 5 (2018) 180029. doi:10.1038/sdata.2018.29.

[10] M. Franz, C. T. Lopes, D. Fong, M. Kucera, M. Cheung, M. C. Siper, G. Huck, Y. Dong, O. Sümer, G. D. Bader, Cytoscape.js 2023 update: a graph theory library for visualization and analysis, Bioinformatics 39 (1) (2023) btad031. doi:10.1093/bioinformatics/btad031.

[11] N. L. Pollesch, D. L. Villeneuve, J. M. O’Brien, Extracting and benchmarking emerging adverse outcome pathway knowledge, Toxicological Sciences 168 (2) (2019) 349–364. doi:10.1093/toxsci/kfz006.

[12] M. D. Wilkinson, M. Dumontier, I. J. Aalbersberg, G. Appleton, M. Axton, A. Baak, et al., The FAIR guiding principles for scientific data management and stewardship, Scientific Data 3 (2016) 160018. doi:10.1038/sdata.2016.18.

[13] H. M. Mortensen, M. Gromelski, G. Hench, M. Martens, et al., The FAIR AOP roadmap for 2025: Advancing findability, accessibility, interoperability, and re-usability of adverse outcome pathways, Computational Toxicology 35 (2025) 100368. doi:10.1016/j.comtox.2025.100368.

